# Dorsolateral pulvinar contributes to cortical scene-selective network coupling

**DOI:** 10.64898/2026.12.15.774259

**Authors:** Alireza Javadi, Hamid Soltanian-Zadeh, Mehdi Sanayei, Karim Rajaei

## Abstract

The pulvinar has been implicated in object perception, including the perception of faces and bodies. Given that cortical scene-selective areas, like other parts of the cortex, are connected with the pulvinar, it is surprising that little is known about the role of the pulvinar in scene processing. Recent work has identified a face- and body-selective region in the human pulvinar, but whether the pulvinar contributes to scene processing remains unclear. Using the Natural Scenes Dataset (NSD) and two methods for measuring coupling between brain areas, correlation and connective-field modeling, we showed that the cortical scene-selective areas are functionally coupled with the dorsolateral pulvinar (dlPul). This organization was replicated in an independent 7T dataset (LAION-fMRI). Furthermore, a third to a half of the coupling among the cortical scene-selective areas was shared with dlPul. This is consistent with work in macaque monkeys showing that the pulvinar contributes to interactions between cortical areas, which, to our knowledge, has not been shown in humans.

## Introduction

The role of thalamus in some object perception including faces and bodies has been shown before (Arcaro et al., 2018; Guest et al., 2026). There are reports about pulvinar neurons, a higher-order thalamic nucleus, responding preferentially to evolutionarily relevant images containing face (Maior et al., 2010; Nguyen et al., 2013), or snakes (Van Le et al., 2013), in macaque monkeys. In humans, functional imaging studies revealed that pulvinar regions respond to high level images like face or body (Arcaro et al., 2018; Guest et al., 2026; Morris et al., 1999; Vuilleumier et al., 2003). There are reports of pulvinar, mostly in the ventral subregion, responding to simple visual features like contrast (Arcaro et al., 2015; Kastner et al., 2004), oriented lines (Bender, 1982; Petersen et al., 1985), and motion (Berman & Wurtz, 2011; Villeneuve et al., 2005).

Pulvinar has reciprocal connections with all of the visual areas both in the monkey (Kaas & Lyon, 2007; Shipp, 2003) and human (Arcaro et al., 2015, 2018; Behrens et al., 2003), including cortical areas that are part of the scene processing network (Baleydier & Mauguiere, 1985). It is then expected to observe scene selectivity in parts of pulvinar that have those connections, and it is not unreasonable to hypothesize that part of pulvinar can be included in the scene processing network.

Few studies have looked at scenes in the pulvinar. It is reported that the ventral pulvinar differentiates faces from scenes (Arcaro et al., 2018), and a meta-analysis associated the pulvinar with the processing of emotional scenes (Sabatinelli et al., 2011). Guest et al., 2026, using the 7T Natural Scenes Dataset (NSD), found that parts of pulvinar respond preferentially to faces or bodies. This area, in the posteromedial part of the pulvinar, has a strong coupling with the extrastriate body area (EBA) which itself is selective for body part. The same group also modeled the background of the images, a possible proxy for scene content, but this model explained little variance in the pulvinar, and they did not examine it further.

Visual scene perception relies on separate and different areas in cortex that have been identified by their preference in scene stimulus rather than other visual stimulus (Epstein & Baker, 2019; Epstein & Kanwisher, 1998). In humans, there are three main scene-selective areas named the parahippocampal place area (PPA) (Epstein & Kanwisher, 1998), the occipital place area (OPA) (Dilks et al., 2013), and the retrosplenial complex (RSC) (Epstein, 2008; Maguire, 2001); these areas contribute to scene recognition (Dilks et al., 2013; Epstein & Baker, 2019), spatial perception (Kamps et al., 2016; Park et al., 2011), spatial navigation (Epstein, 2008; Epstein et al., 2017; Julian et al., 2016), and guidance of visual search (M. Peelen & Kastner, 2014; Preston et al., 2013). Scene processing is not limited to the cerebral cortex, as there are reports of the involvement of thalamus and amygdala (Sabatinelli et al., 2011), and the hippocampus (Hodgetts et al., 2016; Lee et al., 2012; Zeidman et al., 2015) in scene perception. Whether these subcortical areas contribute to the processing of scenes by cortical scene-selective areas or not is not known.

A role of the pulvinar in the interaction between cortical areas has been shown in macaque monkeys for area V4-inferotemporal cortex (Saalmann et al., 2012), V4-LIP (Eradath et al., 2021; Kastner et al., 2020), and LIP-FEF (Fiebelkorn et al., 2019), but not in humans, as far as we know.

We looked for the coupling of the pulvinar and the cortical scene-selective areas using two analytic methods, correlation and connective field, on the Natural Scenes Dataset (NSD). NSD is a 7T dataset that gives a higher signal-to-noise ratio, which is important for studying deep structures like the thalamus (Allen et al., 2022; Triantafyllou et al., 2005). We asked whether the responses of the three cortical scene-selective areas, PPA, OPA and RSC, are coupled with the activity of any part of the pulvinar, whether this coupling remains when the contribution of early visual areas is removed, and where in the pulvinar it lies. We also asked whether part of the coupling between these cortical scene-selective areas is shared with the pulvinar. Finally, to test whether this organization holds in other participants and images, we repeated the connective field analysis in a second 7T dataset, LAION-fMRI (Zerbe et al., 2026).

## Materials and Methods

### Participants and data

We used the Natural Scenes Dataset (NSD) (Allen et al., 2022), in which eight participants viewed color photographs from the COCO database (Lin et al., 2014) while their brains were scanned at 7 T (whole-brain gradient-echo EPI, 1.8 mm isotropic voxels, repetition time 1.6 s). Each image was shown for 3 s, followed by 1 s of blank screen, and participants reported whether they had seen the image before. A session contained 750 trials. Participants 1, 2, 5 and 7 completed 40 sessions, participants 3 and 6 completed 32, and participants 4 and 8 completed 30. Each participant saw up to 10,000 different images, each three times, and the three presentations of an image were spread across the sessions.

We used the single-trial response estimates (betas) provided by NSD (version 3, estimated with GLMsingle, which includes GLMdenoise and ridge regression (Prince et al., 2022)). Responses of the thalamus and the cortical region means came from the 1.0-mm volume in each participant’s own space. For the cortical surface, we used the betas that NSD provides on fsaverage (Fischl, 2012). The fsaverage surface is a template of the human cortex. The cortex of each participant is matched to this template by its folds, so that each point of the template, called a vertex, falls on the same part of the cortex in every participant. This allowed us to compare and average the maps of the participants. We converted the betas of every voxel and every vertex to z-scores within each session, so that differences between sessions did not enter the analyses.

### Regions of interest

We analyzed the four thalamic regions that NSD provides for each participant: the lateral geniculate nucleus (LGN), the ventral pulvinar (vPul), the dorsolateral pulvinar (dlPul), and the dorsomedial pulvinar (dmPul). These regions come from functional atlases of the human thalamus, which were defined by retinotopic maps and by the functional connectivity of the thalamus with cortex (Arcaro et al., 2015) and which NSD transferred to each participant. They cover only a part of the anatomical pulvinar. To include the rest, we also segmented the thalamic nuclei of each participant with FreeSurfer 7.4.1 on NSD’s anatomical reconstruction (Fischl, 2012; Iglesias et al., 2018), and resampled the result to the 1.0-mm functional grid with nearest-neighbor interpolation.

The cortical areas were defined by NSD in each participant. The early visual areas (V1v, V1d, V2v, V2d, V3v, V3d and hV4) came from the population receptive field experiment (Allen et al., 2022; Dumoulin & Wandell, 2008). The face-selective areas (OFA, FFA-1 and FFA-2), the body-selective areas (EBA, FBA-1 and FBA-2), and the scene-selective areas (OPA, PPA, RSC) came from the functional localizer experiment (Stigliani et al., 2015). In the correlation analyses, the value of FFA was the mean of the values of FFA-1 and FFA-2, and the value of FBA the mean of those of FBA-1 and FBA-2. In the connective-field analysis, FFA and FBA were each the union of their two parts, and V1, V2, and V3 the union of their ventral and dorsal parts. FBA-1 was not defined in participants 2 and 7, so their FBA was FBA-2 alone.

### A second dataset: LAION-fMRI

We repeated the connective field analysis in LAION-fMRI (Zerbe et al., 2026), a 7T dataset in which five participants viewed natural images across 30 sessions while performing a continuous recognition task. We used the single-trial estimates provided with the dataset (GLMsingle Prince et al., 2022; 1.8-mm voxels), the first four presentations of each image, and the dataset’s own cortical areas. Because the dataset has no functionally defined subregions of the thalamus, we used the thalamic nuclei segmented with FreeSurfer 7.4.1 in each participant (LGN, PuA, PuI, PuL and PuM; (Iglesias et al., 2018)). The connective fields were computed as for NSD, with 12 ordered pairs of presentations and 1,000 session-preserving shifts, and the maps were moved to MNI space with SynthMorph (Hoffmann et al., 2022). Tests were made across the five participants (t(4)), with FDR correction over the 20 nucleus × category tests.

LAION-fMRI contains four sets of images. Most images are natural photographs of scenes, objects and events, selected from the LAION collection to cover a broad range of natural images (LAION images; 4,887 of the 6,204 images that each participant saw). The others are object photographs from THINGS (706 per participant; (Hebart et al., 2023; Stoinski et al., 2023)), images from NSD (240), and an out-of-distribution set of illusions, Gabor patches, shapes and object cut-outs (371). Connective fields were estimated on the LAION web images (4,882–4,884 per participant); the smaller image sets (THINGS, 705; out-of-distribution, 370; NSD, 240) were not analysed separately.

### Correlation between the thalamus and the cortex

We correlated the signal of each thalamic region (the source) with the signal of every cortical vertex (the target) across images. Each image was shown three times. Noise from head motion, pulsation or arousal arises at the moment of measurement. If the source and the target are taken from the same presentation, they share this noise, and it can produce a correlation that has nothing to do with the image. We therefore always took the source and the target from different presentations of the same image. With three presentations, there are six such ordered pairs; for example, the source from the first presentation and the target from the second. For each pair, we computed the Pearson correlation across images, and we then averaged the six correlations.

For the maps on the cortical surface, we estimated the standard error of the correlation of each vertex across images, which is equivalent to a bootstrap over images. A vertex was called reliable in a participant when its correlation was more than 1.645 standard errors above zero (95%, one-sided). The map shows the mean correlation of the eight participants at the vertices that were reliable in at least five of them (Guest et al., 2026).

For the region-level results, we averaged the correlation over the vertices of each cortical area, using each participant’s own area labels on the fsaverage surface. For each area and thalamic subregion, we compared the observed value with a null distribution built for the same participant. To build the null, for each target presentation, we ordered the images by the time of their presentation and, inside each session, rotated this order by a random number of positions. Each image then received the source signal of another image from the same session, which keeps the slow structure of each session and destroys only the link between the images. We repeated the whole analysis for 10,000 such shifts. The reported values are the observed correlations and the tests use the difference between the observed value and the mean of the participant’s null.

### Partial correlation

To estimate the coupling of a thalamic region with one group of cortical areas that is not shared with another group, we used a partial correlation that is corrected for measurement noise. A partial correlation that uses the signal of a single presentation as the control removes very little, because a single presentation of a cortical area contains a large amount of noise that is not related to the image. We therefore estimated the part of the control that is the same in every presentation of an image. Let *T* be the signal of the thalamic region, *S* the signal of the cortical area or group of areas whose coupling we want, and *E* the signal of the control. Because *T*, *S* and *E* were taken from three different presentations of an image, their measurement noise is independent, and the partial correlation is:

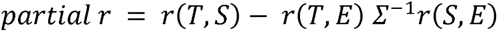

where *r(·,·)* are correlations between the different presentations, and *Σ* is the correlation matrix of the control areas between different presentations, averaged over the six ordered pairs and made symmetric. *Σ* is the correlation matrix of the image-driven part of the controls, because the noise of different presentations is independent. To keep the matrix inversion stable, we dropped the directions of *Σ* whose eigenvalue was below 0.02. We computed the partial correlation for all six ways of assigning the three presentations to *T*, *S* and *E*, and we averaged them.

To estimate the unique coupling of a thalamic region with the scene-selective areas, *E* was the seven early visual areas (V1v, V1d, V2v, V2d, V3v, V3d and hV4, each as one column) and *S* was the one scene area; the value for the scene-selective areas together was the mean of the values of the three areas. To estimate the unique coupling with the early visual areas, *S* was the mean signal of V1–hV4, and *E* was the three scene areas (OPA, PPA and RSC, each as one column). The share of the coupling that was kept is the group mean of the partial correlation divided by the group mean of the raw correlation. The null distribution was made as before, with 1,000 session-preserving shifts of the thalamic signal and the whole pipeline repeated for each shift.

### Coupling of the scene-selective areas with every thalamic voxel

For each voxel of the thalamus (1.0-mm functional grid, participant’s own space), we computed the different-trial correlation, as above, with the signal of each of the three scene areas, and averaged the three maps. For the partial version, each voxel took the place of *T*, the scene area took the place of *S*, and the seven early visual areas were the controls. We computed all values in the participant’s own space and moved only the resulting maps to the MNI template, using NSD’s transform from the 1.0-mm functional space to MNI. After warping, each participant’s thalamus covers slightly different voxels, so not every voxel has a value from all eight participants. The group map shows the mean over participants, and we tested the voxels, only where at least five participants had values. At each of these voxels, we asked whether the participants’ values were above zero, using a one-sided t-test across the eight participants. Because this test was repeated at every voxel, we corrected the p values for the number of voxels in the pulvinar and LGN with the Benjamini–Hochberg false discovery rate (FDR) procedure (Benjamini & Hochberg, 1995). The percentage of significant voxels of a region is the share of its MNI voxels that passed this test, and the mean voxel r and partial r of a region are the means of its voxels in each participant, which we then tested against zero across participants (two-sided one-sample t-test, FDR-corrected over the four regions, separately for r and partial r).

To describe how the coupling changes along the dorsoventral axis, we assigned every voxel of vPul, dlPul, and dmPul its MNI z coordinate, grouped the voxels in bins of 2 mm, and computed the mean value of each bin in each participant. We kept the bins to which at least five participants contributed, and we tested the values of each bin against zero across participants (two-sided one-sample t-test), with FDR correction over the bins, separately for the correlation and the partial correlation. The share of the coupling kept in a bin is the group mean of the partial correlation divided by the group mean of the correlation in that bin.

### Connective field modeling

A connective field describes the part of a cortical area that best predicts the response of a thalamic voxel (Haak et al., 2013; Knapen, 2021). For each cortical area and each thalamic voxel, we searched among many small patches of the area for the patch that correlates best with the voxel. Patches were Gaussian-weighted averages of the fsaverage betas on the participant’s own mid-gray cortical surface. The patch centers were the vertices of a regular grid that lay inside the area, in both hemispheres, and the widths were 1, 2, 4, 8 and 16 mm. For each image and presentation, the response of a patch was the weighted average of the responses of its vertices. The correlation of a patch with a voxel was computed as in the correlation analysis above. To avoid choosing the best patch and scoring it on the same data, we split the images at random into two halves, chose the best patch on one half, and scored it on the other half; the two directions were averaged, which gave the cross-validated best-spot correlation of an area for a voxel. The null distribution was made with 100 session-preserving shifts of the thalamic signal, and the search for the best patch was repeated for every shift.

For the winner-take-all map, each voxel was assigned to the cortical area with the highest cross-validated best-spot correlation among the early visual areas, the scene-selective areas, the body-selective areas, and the face-selective areas, and then to the category of this area. We computed the share of the voxels of each region won by each category and compared it with the share after the same analysis on the shifted data, which gives the share expected by chance. For each region and category, we tested the difference between the two shares across participants, with FDR correction over the 16 regions × category tests.

For the preference maps and the hotspots, the value of a category at a voxel was the mean cross-validated best-spot correlation of its areas. The preference of a voxel for a category was this value divided by the mean value of the four categories at this voxel. Because this ratio is unstable when its denominator is close to zero, we computed it only for voxels in the pulvinar and LGN whose mean correlation was above 0.01. For each participant, hemisphere and category, the hotspot was the mean MNI position of the 20 voxels with the highest preference. We compared the hotspots with the seed voxels of Guest et al. (for each participant and hemisphere, the voxels with the highest variance explained by their contrast model and by their body model), whose coordinates we took from their published code.

### Coupling between the scene-selective areas and the effect of the dorsolateral pulvinar

We used the mean signals of OPA, PPA, and RSC (both hemispheres) and the mean signal of each thalamic region. The coupling between two scene-selective areas was their correlation between different presentations of the same image, computed as above. To remove the part of this coupling that the two areas share with a third region (the third scene-selective area or a thalamic region), we subtracted from it the product of the two areas’ correlations with that region, divided by that region’s reliability (the correlation of its signal between different presentations). Dividing by the reliability corrects the removed part for the measurement noise of the third region, as in the partial correlation above. For a thalamic region, the drop was tested against the drops obtained after 1,000 session-preserving shifts of that region’s signal in the same participant. For the third scene-selective area, we compared the coupling before and after its removal with a paired t-test across participants, and we compared the drop after removing the third area with the drop after removing the dlPul with a paired t-test. For the per-participant counts (n/8) of the third area, the session-preserving shifts were applied to that area’s signal. To compare the dlPul with the other thalamic regions, we computed, in each participant, the difference between the drop after removing the dlPul and the drop after removing the LGN, vPul or dmPul. Because the same shifts were applied to every thalamic region, they also gave the null distribution of this difference, and we tested it in the same way as the drops, with FDR correction over the nine pair × region comparisons. All other tests of this analysis were FDR-corrected over the three pairs of scene-selective areas, separately for each kind of test and each removed region.

### Statistical analysis

All statistical tests were made across the participants of each dataset (eight in NSD, five in LAION-fMRI). For each participant, we first subtracted the mean of that participant’s own null distribution from the observed value. We then asked whether these values differed from zero, using a one-sample t-test across participants. With the eight NSD participants, this test has 7 degrees of freedom, which we write as t(7); with the five LAION-fMRI participants, it has 4, t(4). Tests were two-sided, with one exception: for the voxel maps of Figure 2, we asked only whether the coupling was above zero (one-sided). For these maps, the region means and the profile in Figure 2, we tested the participants’ values themselves against zero. When a test was repeated, for example over voxels, regions or pairs of areas, we corrected the p values with the Benjamini–Hochberg procedure, and the p values given in the text are the corrected ones. The number n/8 (n/5 in LAION-fMRI) gives the number of participants in whom the observed value was significantly above that participant’s own null distribution (p < 0.05). Dots in the figures show single participants, and confidence intervals (95%) are those of the mean over participants. Because neighboring voxels of the 1.0-mm grid are interpolated from 1.8-mm voxels and are not independent, we never treated voxels as independent samples.

### Software and data availability

We used Python 3.13 (NumPy (Harris et al., 2020), SciPy (Virtanen et al., 2020), nibabel (Brett et al., 2022)), NSD’s code for the coordinate transformations (Allen et al., 2022), FreeSurfer 7.4.1 for the thalamic nuclei (Fischl, 2012), and pycortex for the cortical flat maps (Gao et al., 2015). SynthMorph for registering the LAION-fMRI participants to MNI space (Hoffmann et al., 2022). The data are publicly available from the NSD (Allen et al., 2022) and LAION-fMRI (Zerbe et al., 2026). The code that reproduces every analysis and figure are available at (Javadi, 2026).

## Results

### Dorsolateral pulvinar is part of the scene processing network

We first asked how well the cortical surface vertices were coupled with the lateral geniculate nucleus (LGN) and each functionally defined part of the pulvinar (i.e., ventral, dorsolateral, and dorsomedial). We measured the correlation between the mean activation of each thalamic subregion as a source, with the activation of each vertex of the cortex, as a target.

We found that the LGN was coupled with early visual areas (V1–hV4: r = 0.029, p = 0.0011, 8/8 participants showed significant coupling). It was also weakly coupled with the fusiform face area (FFA) and the occipital face area (OFA), as face-selective areas (r = 0.018, p = 0.012, 7/8), the extrastriate body area (EBA) and the fusiform body area (FBA), as body-selective areas (r = 0.009, p = 0.047, 6/8), and the parahippocampal place area (PPA), the occipital place area (OPA), and the retrosplenial complex (RSC) as scene-selective areas (r = 0.012, p = 0.038, 6/8; Figure 1A, B; values for every area in Supplementary Table 1; single participants in Supplementary Figure 1).

**Figure 1.**
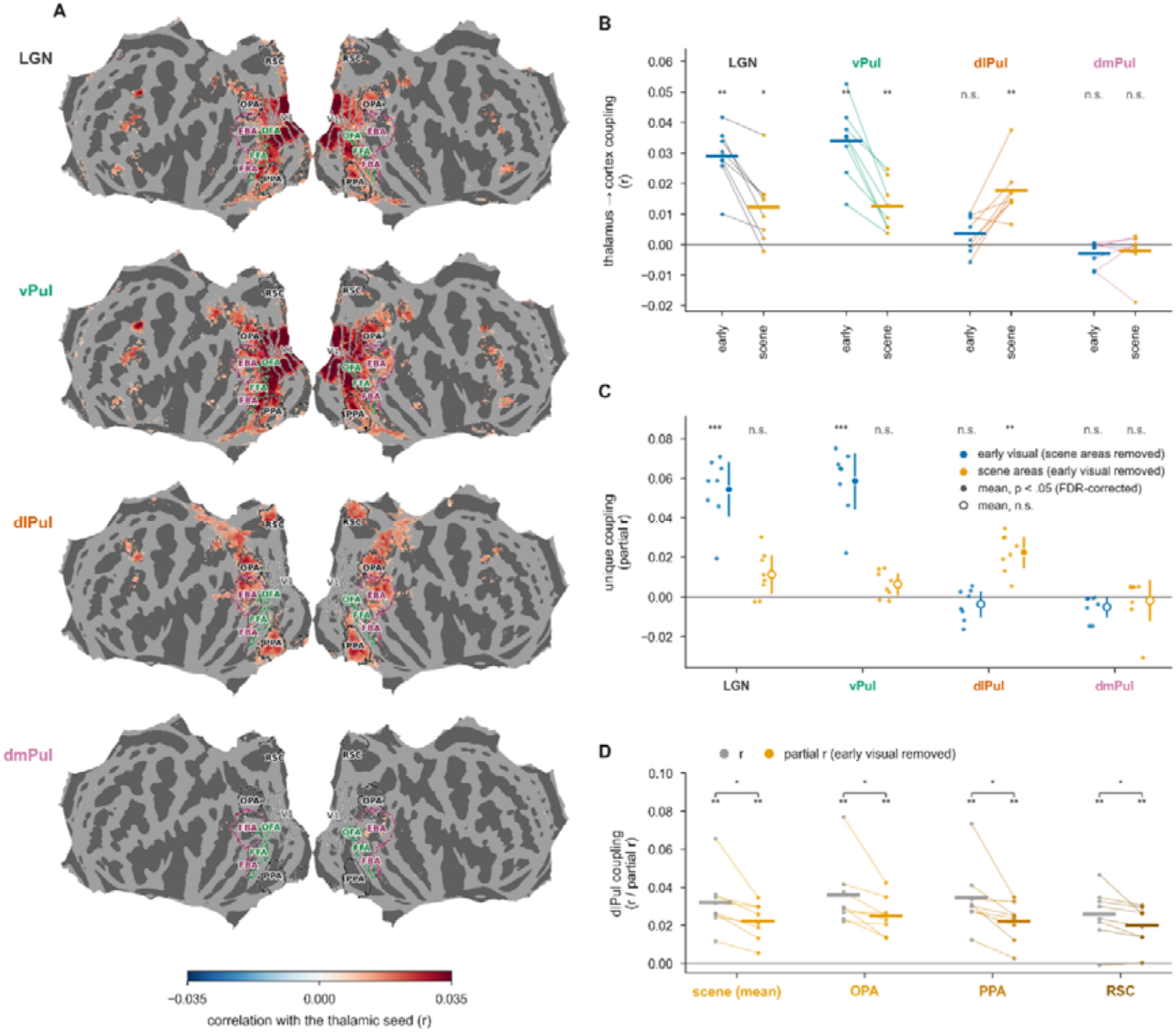
Coupling of thalamic subregions with the cortex. A. Coupling of each thalamic subregion with cortex separately (group mean of the different-trial correlation, r, on the flattened cortical surface; color scale ±0.035; shown where the correlation was reliable (bootstrap) in ≥5 of 8 participants). B. Coupling of each thalamic subregion with early visual cortex and scene-selective areas separately (mean r over each area’s vertices; dots and thin lines, the 8 participants; thick lines, means; each column tested against the participant’s own null of 10,000 session-preserving shifts). C. The effect of removing the scene-selective areas on the correlation of early visual cortex with each thalamic subregion, and vice versa (noise-corrected partial r with the 3 scene areas or the 7 early visual areas removed; dots, participants; large markers and bars, mean and 95% CI; 1,000 shifts). D. The effect of removing early visual cortex on dlPul’s correlation with the scene-selective areas, together and separately (r and partial r; dots and thin lines, individual participants; thick lines, means; brackets, paired t(7); 1,000 shifts). n = 8 participants. Stars: *p < 0.05, **p < 0.01, ***p < 0.001; n.s., not significant; filled markers, p < 0.05; open markers, not significant; two-sided t(7) across participants against each participant’s own null distribution, FDR-corrected.

We found a similar pattern in the ventral pulvinar (vPul), which was coupled with early visual areas (V1–hV4: r = 0.034, p = 0.0011, 8/8). As previously reported (Arcaro et al., 2015; Guest et al., 2026), the ventral pulvinar was also coupled with the face-selective areas (OFA and FFA: r = 0.028, p = 0.0011, 8/8) and the body-selective areas (EBA and FBA: r = 0.017, p = 0.0035, 8/8). Its coupling with the scene-selective areas was weaker than face- and body-selective areas (PPA, OPA, and RSC: r = 0.013, p = 0.008, 8/8, Figure 1A, B).

In the dorsomedial pulvinar (dmPul), we found no coupling with early visual areas (V1–hV4: r = −0.003, p = 0.12), the face-selective areas (OFA and FFA: r = 0.003, p = 0.4), the body-selective areas (EBA and FBA: r = 0.004, p = 0.33), or the scene-selective areas (PPA, OPA and RSC: r = −0.002, p = 0.51).

In the dorsolateral pulvinar (dlPul), we found no coupling with early visual areas (V1–hV4: r = 0.003, p = 0.22), or the face-selective areas (OFA and FFA: r = 0.002, p = 0.64). Instead, it was coupled with the body-selective areas (EBA and FBA: r = 0.011, p = 0.0046, 7/8) and, most strongly, with the scene-selective areas (PPA, OPA and RSC: r = 0.018, p = 0.0035, 8/8). Coupling between each thalamic region and each cortical area is presented in Supplementary Table 1.

Because scene-selective areas receive input from and share visual representations with early visual areas (Epstein & Baker, 2019; Nasr et al., 2014), a thalamic region coupled with early visual cortex could appear coupled with scene areas through that shared pathway rather than through a direct relationship. To test these possibilities, we computed each thalamic subregion’s unique coupling with the scene-selective areas by partial correlation, while controlling for the activity of the early visual areas (V1v, V1d, V2v, V2d, V3v, V3d, hV4). We also computed the unique coupling of each thalamic subregion with early visual areas, while the influence of PPA, OPA, and RSC was removed.

We found that the LGN was uniquely coupled with early visual areas (partial r = 0.054, p = 3.4 × 10^−4^, 8/8), but no significant unique coupling with scene-selective areas (partial r = 0.011, p = 0.058; Figure 1C). In the vPul, the same effect was present. There was unique coupling with early visual areas (partial r = 0.059, p = 3.4 × 10^−4^, 8/8), but no significant unique coupling with scene-selective areas (partial r = 0.006, p = 0.059). The dmPul had no unique coupling with either early visual (partial r = −0.005, p = 0.091) or scene-selective areas (partial r = −0.002, p = 0.72). In the dlPul, we found no unique coupling with early visual areas (partial r = −0.004, p = 0.29), but a unique coupling with scene-selective areas (partial r = 0.022, p = 0.0014, 7/8).

This unique scene coupling between dlPul and scene-selective areas held when we computed it for OPA (partial r = 0.025, p = 0.0012, 8/8), PPA (partial r = 0.022, p = 0.0019, 7/8), and RSC (partial r = 0.020, p = 0.0031, 7/8) separately. Removing early visual areas reduced the correlation between the mean activity of dlPul and that of each scene-selective area, averaged over the three area**s** (from r = 0.032, to partial r = 0.022, p = 0.034, lower in 8/8), showing that about 70% of this coupling was not due to contribution of early visual areas. The same pattern was observed when we restricted our analysis to each cortical scene-selective area: PPA (64% kept, p = 0.034), OPA (70% kept, p = 0.034), RSC (78% kept, p = 0.041, Figure 1D).

Together, these results show a dissociation. LGN and vPul coupled with scene-selective areas mostly through their shared relationship with early visual areas, whereas dlPul coupled with scene-selective areas independently of early visual areas. dmPul showed no coupling with either. Removing what dlPul shares with vPul, LGN or dmPul left its coupling with the scene-selective areas, whereas the coupling of vPul and LGN beyond dlPul remained mainly in early visual and ventral occipitotemporal cortex (Supplementary Figure 2).

In the previous analysis, we used functionally defined thalamic subregions as seeds and found that dlPul uniquely couples with the scene-selective areas in the cortex. In order to make sure that our analyses were robust and to characterize the spatial distribution of coupling within the pulvinar, we reversed the analysis direction: we used the mean activity of cortical scene areas (PPA, OPA, and RSC) as the source and measured coupling at every thalamic voxel (as the target), averaged over cortical areas. We replicated this analysis with the mean activity of each cortical scene area as the source as well (Supplementary Figure 3).

We found that scene-selective areas were significantly coupled with 58% of voxels in vPul (Figure 2A, mean voxel r = 0.006, p = 0.0083, 8/8; single participants in Supplementary Figure 4), and 72% of voxels in dlPul (mean voxel r = 0.011, p = 0.0066, 8/8), which is in line with our previous result.

**Figure 2.**
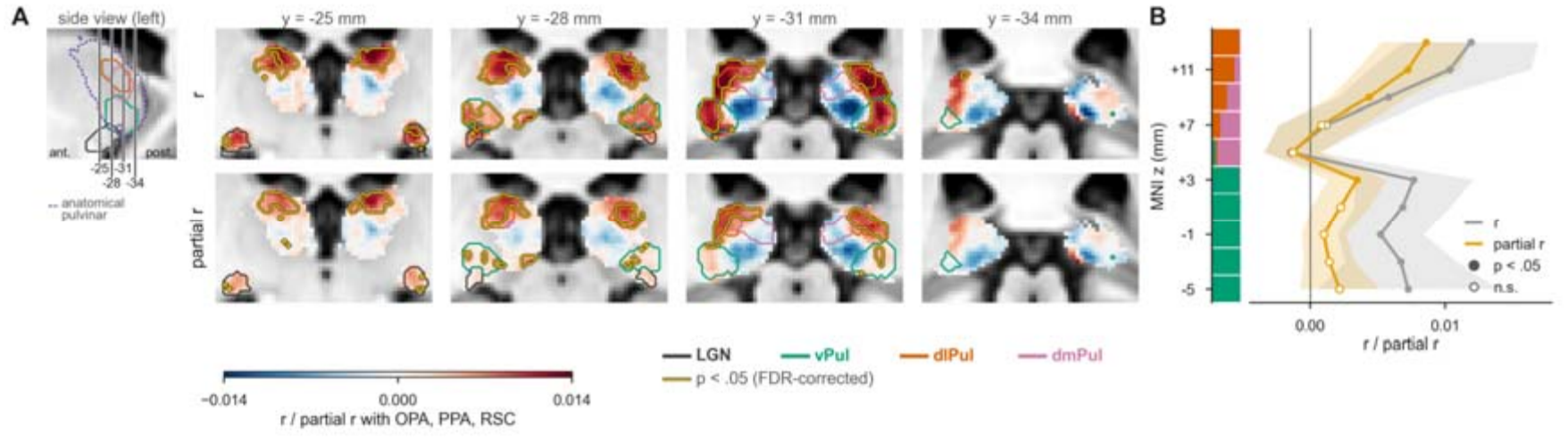
The dorsolateral pulvinar couples with scene-selective areas. A. Top: Correlation of the scene-selective areas (PPA, OPA and RSC) with each thalamic voxel (the three maps averaged; mean of 8 participants; coronal slices at y = −25, −28, −31 and −34 mm; color scale ±0.014). Bottom: Partialing out the correlation of the early visual areas (seven areas: V1v, V1d, V2v, V2d, V3v, V3d and hV4) from the correlation of the scene-selective areas with each thalamic voxel (noise-corrected partial r). Yellow contours indicate significant voxels (one-sided t(7) across participants, p < 0.05, FDR-corrected over voxels). Left, side view of the left thalamus (mean T1 at x = −16 mm; anterior on the left) showing where the slices lie, with the LGN, vPul, dlPul and dmPul (solid) and the anatomical pulvinar (dashed) projected onto it; the maps are shown within the anatomical pulvinar and the LGN. B. Coupling of the scene-selective areas with the pulvinar from inferior to superior, as r and as partial r with early visual cortex removed. Pulvinar voxels were grouped in 2-mm bins of MNI z (bins with ≥ 5 of 8 participants); the colored bar shows the share of vPul, dlPul and dmPul voxels in each bin. Lines show the mean of 8 participants and shaded bands the 95% CI. Filled markers: p < 0.05 (two-sided one-sample t-test against 0, FDR-corrected over the bins, separately for r and partial r); open markers, not significant.

Furthermore, to test whether this coupling came through early visual cortex, we computed the partial correlation of each voxel with the scene-selective areas, controlling for the seven early visual areas (V1v, V1d, V2v, V2d, V3v, V3d and hV4). We found that the significant voxels in the vPul reduced from 58% to 9% of all vPul voxels (mean voxel partial r = 0.002, p = 0.042, 4/8) and 27% of the coupling remained. Contrary to that, we found that in dlPul, significant voxels reduced from 72% to 58% of all dlPul voxels (mean partial r = 0.007, p = 0.0022, 7/8), and 69% of the coupling remained.

To see how this coupling is distributed along the dorsoventral axis, we grouped pulvinar voxels into 2-mm bins of height and averaged their coupling with the scene-selective areas in each bin (Figure 2B). Before controlling for early visual areas, the profile has two peaks, one in the dorsal pulvinar (dorsal peak at z = +13 mm: r = 0.012, p = 0.0078, 8/8) and another, which is smaller, in the ventral pulvinar (ventral peak at z = +3 mm: r = 0.008, p = 0.01, 7/8). Between them, the coupling falls to about zero (z = +5 mm: r = −0.001, p = 0.16; z = +7 mm: r = 0.001, p = 0.46). After controlling for the early visual areas, the dorsal peak remained with a small decrease, but still 72% of the coupling remained (partial r = 0.009, p = 0.0049, 7/8). In contrast, the ventral peak almost disappeared. In the three most ventral bins, only 30%, 21% and 19% of the coupling remained, and none of them was significant (z = −5 mm: partial r = 0.002, p = 0.17; z = −3 mm: partial r = 0.001, p = 0.17; z = −1 mm: partial r = 0.001, p = 0.21). Slightly more dorsal, at z = +1 mm, 33% of the coupling remained, which was still not significant (partial r = 0.002, p = 0.088). Only further dorsal, next to the dorsal pulvinar (z = +3 mm), did a small but significant coupling remain (45%, partial r = 0.003, p = 0.022, 6/8). Thus, at the voxel level, scene-selective coupling in the ventral part of the pulvinar was carried through the early visual areas, whereas the dorsal pulvinar’s scene-selective coupling was largely independent of them, confirming the dissociation observed at the ROI level.

### Scene-selective preference voxels are within dlPul

Our result in the previous section was based on the definition of vPul, dlPul, and dmPul, which in itself, was based on NSD metadata. That definition came from retinotopic mapping, anatomical borders, and known functional connectivity between pulvinar and cortex. To investigate whether our reported findings respect these boundaries, or whether there are thalamic voxels outside these subregions with high coupling values with cortical areas, we used connective field (CF) modeling (Haak et al., 2013). CF modeling allowed us to find, for each thalamic voxel, the best spot in each cortical area, that is, the patch of the area that has the highest correlation with that voxel.

We computed the coupling, based on CF modeling, for each voxel of thalamus and the best spot of early visual areas (V1, V2, V3 and hV4, each with its ventral and dorsal parts combined), body selective areas (EBA, FBA), face selective areas (OFA, FFA), and scene-selective areas (PPA, OPA, and RSC). We assigned each thalamic voxel to the category of the cortical area that yielded the highest coupling called winner-take-all approach in CF modeling.

We found that 50% of dlPul voxels were assigned to scene-selective areas (p = 0.018, 7/8; Figure 3A; single participants in Supplementary Figure 5), and 27% of its voxels were assigned to body-selective areas too (p = 0.093). On the other hand, 51% of the voxels of the vPul and 62% of the voxels of the LGN were assigned to early visual areas (vPul: p = 0.0085, 5/8; LGN: p = 0.0016, 7/8). The dmPul was related to body-selective areas, with about 33% of its voxels (p = 0.027, 5/8), whereas face-selective areas won 21% (p = 0.17).

**Figure 3.**
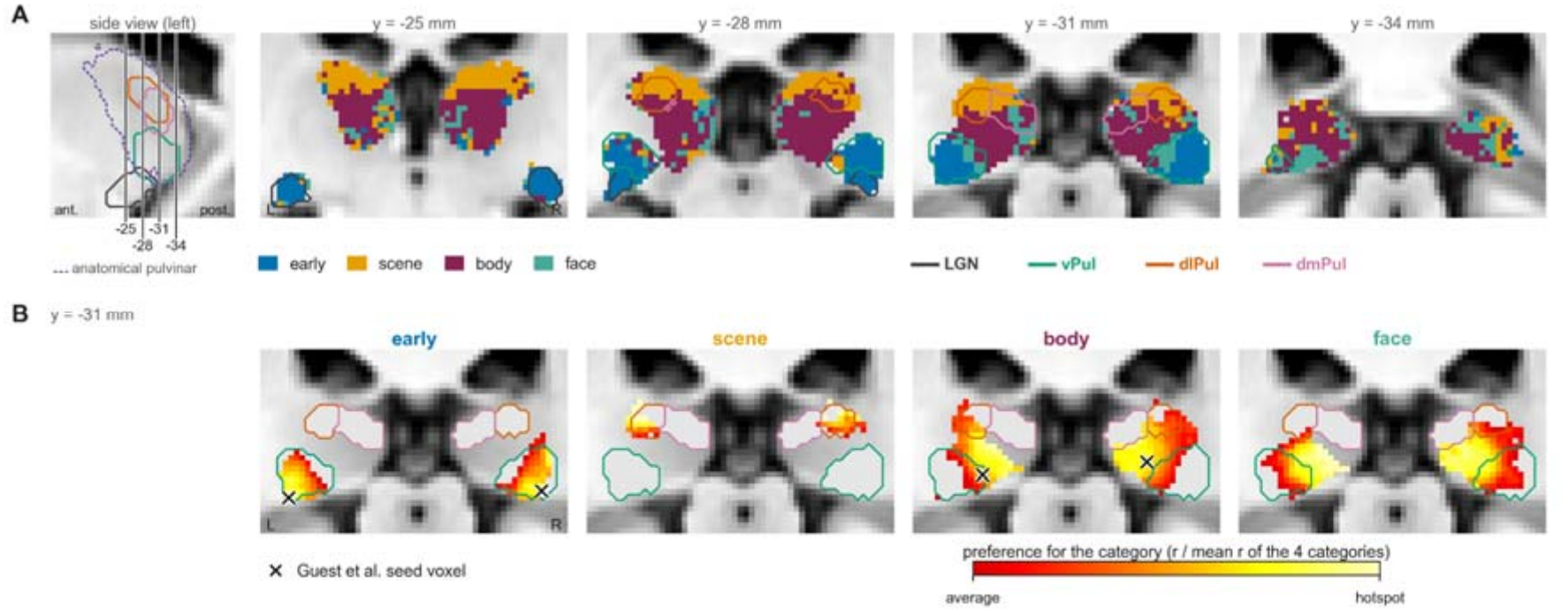
Cortical categories coupled with each part of the pulvinar. A. Winner-take-all map of connective fields, with each cortical area as the source and each voxel of the pulvinar and LGN as the target. For every voxel, the area whose best patch gave the highest cross-validated correlation won. The color shows the category whose winning share most exceeded chance across participants; voxels where no category exceeded chance by more than 0.02 are left blank. The categories were early visual (V1–hV4), scene-selective (OPA, PPA, RSC), body-selective (EBA, FBA) and face-selective (OFA, FFA). Chance was the share won after session-preserving shifts of the image order (100 shifts). Coronal slices at y = −25, −28, −31 and −34 mm. Left, side view of the left thalamus (mean T1 at x = −16 mm; anterior on the left) showing where the slices lie, with the outlines projected onto it. B. Preference of each voxel for each category at y = −31 mm. Preference is the category’s cross-validated correlation divided by the mean over the four categories (computed where this mean exceeded 0.01). The color runs from the average (dark red) to the category’s hotspot (the 20th-highest preference in each hemisphere, averaged over the two; bright yellow), and only voxels with above-average preference are shown. Crosses mark the mean position of the seed voxels of Guest et al. (projected onto the slice): the contrast peak in the early panel and the body peak in the body panel. Group maps (n = 8) are shown in MNI space on the participants’ mean T1 image. Outlines: LGN (dark gray), vPul (green), dlPul (orange) and dmPul (pink); dashed, anatomical pulvinar (side view only). L, left; R, right.

The winner-take-all approach assigned each voxel to a single category (early visual, scene-, body- and face-selective areas in cortex), but it did not show how strongly a voxel preferred that category over the others. To see where in the pulvinar and LGN each category of cortical areas was preferred, for each voxel and each category, we normalized the CF coupling value by the mean coupling of all the four mentioned categories. A ratio above 1 for a category at one voxel, means that the voxel was more strongly coupled with that category than with the four categories on average. Because this ratio is unstable when the signal-to-noise ratio is low and the mean coupling is close to zero, we computed it only for voxels whose mean coupling exceeded r = 0.01. This approach left us with 32% and 61% of the voxels in the pulvinar and LGN, respectively (Figure 3B, y = −31 mm). Then we took the hotspot of each category, the center of the 20 voxels with the highest preference, for each participant and each hemisphere, separately.

We found that the hotspot of highest coupling to early visual areas was within the boundaries of the LGN and the lateral part of the vPul (MNI |x| = 22.2 mm, y = −28.6 mm, z = −3.3 mm). This hotspot was on average 2.3 mm away from the contrast-peak voxel reported by Guest et al. The hotspots of the highest coupling to body- and face-selective areas were in the medial pulvinar (body: |x| = 12.8, y = −29.3, z = +4.2 mm; face: |x| = 13.7, y = −30.4, z = +2.3 mm), 5.5 and 3.5 mm away from the body-peak voxel of Guest et al. The hotspot of scene-selective areas was mostly within the boundary of dlPul (|x| = 14.5, y = −28.6, z = +9.9 mm).

To test whether this organization can be seen in another dataset, we repeated the connective field analysis in LAION-fMRI, using FreeSurfer’s thalamic nuclei because the dataset has no functionally defined subregions of the thalamus. The preference maps had a similar layout to NSD (Supplementary Figure 6): early visual areas were preferred in the LGN, body- and face-selective areas in the medial and inferior pulvinar, and scene-selective areas in the lateral and dorsal pulvinar. The scene-selective areas won more voxels than expected by chance in PuL (p = 0.036, 3/5) and PuM (p = 0.020, 4/5), the two nuclei that contain dlPul in NSD (76% of dlPul voxels lie in PuM and 18% in PuL).

### dlPul contributes to cortical scene-network coupling

We were interested to find out how much dlPul is embedded in the scene processing network. In order to do that, we computed the coupling between any two cortical scene-selective areas (e.g., PPA and OPA), while controlling for the part shared with the dlPul. We found that the coupling between PPA and OPA was reduced significantly from r = 0.231 to r = 0.142 (p = 0.0052, 8/8; Figure 4A) after removing the part shared with the dlPul. The pattern was observed for PPA–RSC (from r = 0.198, to r = 0.130, p = 0.0041, 7/8) and OPA–RSC coupling as well (from r = 0.120, to r = 0.055, p = 0.0041, 7/8). We also calculated OPA–PPA coupling before and after removing the part shared with RSC. Again, the coupling between them was significantly reduced (to r = 0.114, p = 2.1 × 10^−4^, 8/8). We found the same pattern when we replicated the analysis for PPA–RSC after removing OPA (r = 0.063, p = 2.1 × 10^−4^, 8/8), and for OPA–RSC after removing PPA (r = −0.018, p = 2.1 × 10^−4^, 8/8). Removing the third scene-selective area had a larger effect on the coupling of the other two than removing the dlPul (PPA–RSC: p = 0.0044; OPA–RSC: p = 0.0044), except for OPA–PPA, where removing RSC dropped the coupling as much as removing the dlPul (p = 0.13). Removing the part shared with LGN or dmPul had no significant effect on the coupling between the scene-selective areas (LGN: all p ≥ 0.10; dmPul: all p ≥ 0.51; Figure 4B). Removing the part shared with vPul lowered only the OPA–PPA coupling, and only slightly (from r = 0.231 to r = 0.206, p = 0.022, 8/8; PPA–RSC and OPA–RSC: p = 0.28). In every pair, removing the dlPul lowered the coupling more than removing the LGN, vPul or dmPul (all p ≤ 0.015, 6–7/8).

**Figure 4.**
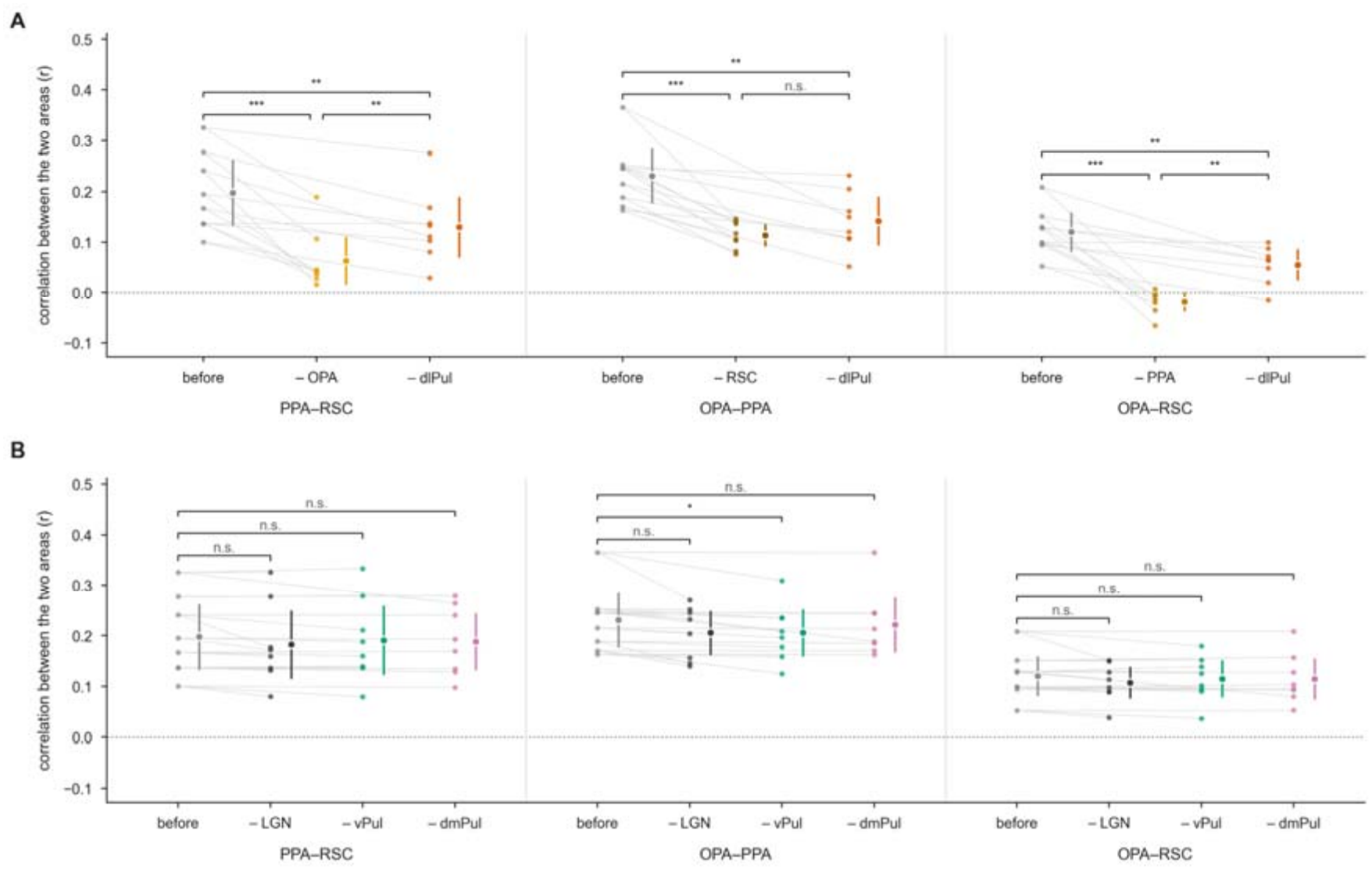
The dlPul and the coupling between scene-selective areas. Correlation between the responses of each pair of scene-selective areas (PPA–RSC, OPA–PPA and OPA–RSC) to the images before (gray) and after removing the part of the coupling shared with another region. Correlations were computed between different presentations of the same images. The part shared with a region was estimated as the product of each area’s correlation with that region, divided by that region’s reliability (the correlation between its responses on different presentations) to correct for its measurement noise, and subtracted from the correlation between the two areas. A. Removal of the part shared with the third scene-selective area (yellow to brown) and with the dlPul (orange). B. Removal of the part shared with the LGN (dark gray), vPul (green) or dmPul (pink); the values before removal are the same as in A. Dots show the eight participants (gray lines link each participant’s values) and large markers the mean ± 95% CI. Brackets compare the coupling before and after each removal. For a thalamic region, the drop was tested against each participant’s null distribution from 1,000 session-preserving circular shifts of that region’s responses; for the third scene-selective area, with a paired t-test. In A, a third bracket compares the drop after removing the third area with the drop after removing the dlPul (paired t-test). All tests are t(7) with Benjamini–Hochberg correction over the three pairs, separately for each kind of bracket and each removed region; *p < 0.05, **p < 0.01, ***p < 0.001; n.s., not significant.

Together, these results indicate that dlPul is functionally embedded in the cortical scene-processing network and contributes to the shared coupling among scene-selective cortical areas.

## Discussion

Our findings on natural scene images from NSD showed coupling between dorsolateral pulvinar (dlPul), a thalamic subregion, and the three cortical scene-selective areas (OPA, PPA, RSC). We showed this result by using both correlation and connective field (CF) analyses. The organization of the connective fields was similar in a second 7T dataset, LAION-fMRI, with other participants and images. Furthermore, we found that this coupling remained after controlling for the contribution of the early visual areas. We also found that the part of the pulvinar coupled with the scene-selective areas lies in dlPul, which was distinct from pulvinar areas related to early visual (Arcaro et al., 2015), body, and face processing (Guest et al., 2026). As expected, we found cortical scene-selective areas are correlated with each other. We found that part of this cortico-cortical correlation is shared with the third cortical scene-selective area, and unexpectedly, that some of their correlation (more than 30%) is shared with the dlPul.

At first glance our result might look different from a recent study on the body selectivity in the posteromedial pulvinar in humans using the same images and the same dataset (Guest et al., 2026). In that study, researchers did not find any scene-selective region in the pulvinar. One reason for this discrepancy might be the method they chose to take scene selectivity into account. They derived several stimulus-based models for their pRF analysis, including a foreground model based on semantic segmentation of the images. This model identified foreground objects in each image, representing their locations as a binary mask. The resulting mask was used as the foreground model, while its inverse, representing the remaining image regions, was used as the background model. The background model, which may serve as a proxy for scene information in images, explained less variance than the low- and high-level processing models, and therefore provided no evidence for a scene-selective area in the pulvinar. In reality, a scene is more than just what is not in the foreground. A lot of what we perceive as a scene is through information both foreground and background provide (Aminoff & Durham, 2023; Brandman & Peelen, 2023; Davenport & Potter, 2004; Javadi et al., 2026; Oliva & Torralba, 2007; M. V. Peelen et al., 2023; Rajaei et al., 2026). So, their lack of finding a scene-selective region in pulvinar might be restricted to the model they chose.

Interestingly, we could replicate their finding on the body-selective area and contrast-selective area in the medial part of the posterior pulvinar, and ventral part of the pulvinar (and LGN), respectively. The distances between the center of the hotspot for the body and contrast selectivity with ours were 5.5 mm and 2.3 mm in the MNI coordinate. The hotspot of the preference for the scene-selective areas was within the borders of the dlPul, located above the body- and face-related territories (6.4 mm, and 8.2 mm away from them, respectively). This finding extends the previously described functional organization of the pulvinar by suggesting that its interactions with the visual cortex may also involve areas associated with higher-level scene processing.

This broader pattern of cortical coupling raises the question of what role the pulvinar might play in its interaction with visual cortical areas. Electrophysiological studies in macaques have shown that neurons in the lateral and inferior pulvinar exhibit diverse visual response properties such as sensitivity to visual pattern (Bender, 1982; Petersen et al., 1985), color (Felsten et al., 1983), and stimulus motion (Berman & Wurtz, 2011; Petersen et al., 1985). Furthermore, pulvinar visual responses are influenced by behavioral and contextual factors (Komura et al., 2013; Petersen et al., 1985; Robinson & Petersen, 1992). The lateral pulvinar neurons can also integrate information across the visual field rather than act as a simple relay (Merabet et al., 1998; Sherman & Guillery, 2002). Our result that part of the cortico–cortical coupling between the cortical scene-selective areas is shared with dlPul is in line with those findings. Furthermore, the pulvinar regulates the transmission of information between cortical areas. The pulvinar coordinates the activity of different parts of the visual cortex, within the ventral pathway (V4 and TEO) during attention (Saalmann et al., 2012), within the dorsal pathway (LIP and FEF) during attention (Fiebelkorn et al., 2019), and between the ventral and dorsal pathways (V4 and LIP) even during passive viewing (Eradath et al., 2021). Whether the pulvinar coordinates neuronal activity in different parts of the cortex during natural vision has not been explicitly shown.

Most of what we know about human scene processing comes from studies of the cortex (Dilks et al., 2022; Epstein & Baker, 2019). Our results add a part of the thalamus, dlPul, to this network. The three scene-selective areas that we studied in this work have different roles. OPA is involved in navigating the visible scene and in perceiving its layout (Bonner & Epstein, 2017; Julian et al., 2016; Kamps et al., 2016), PPA represents the geometry of the local environment (Epstein & Kanwisher, 1998; Kravitz et al., 2011; Park et al., 2011), and RSC links the current view to memory and what we know about the surrounding place (Epstein, 2008; Marchette et al., 2014; Vann et al., 2009). Despite these differences, the dlPul was coupled with the three areas with similar strength, and it shared more than a third of the coupling between each pair of them. Thus, the dlPul seems to be related to the processes that the three areas have in common, which is the spatial structure of the scene (Epstein & Baker, 2019; Kravitz et al., 2011).

Our work adds a specific pulvinar subregion to other subcortical areas that are shown to process scenes, like amygdala (Sabatinelli et al., 2011), and the hippocampus (Hodgetts et al., 2016; Zeidman et al., 2015). Together with those studies, our results suggest that the scene processing network has an important subcortical part. In order to study scene perception, like other domains of perception, it is necessary to study both cortex and subcortical areas at the same time. Large 7T datasets such as NSD and LAION-fMRI open the door to such an endeavor.

## Acknowledgements

We thank Reza Rajimehr for insightful comments that improved the analyses and their presentation. This research received no specific grant from any funding agency in the public, commercial, or not-for-profit sectors. No generative AI or AI-assisted tools were used in the generation, analysis, or visualization of data, including figures. AI-assisted tools were used solely for language editing to improve clarity and readability

## Data availability

The Natural Scenes Dataset is available at https://naturalscenesdataset.org to users who accept its terms of use (Allen et al., 2022). The LAION-fMRI dataset is publicly available at https://laion-fmri.hebartlab.com (Zerbe et al., 2026).

## Code availability

All analysis and figure code is available at https://github.com/alirezajavady/pulvinar-scene-network and archived on Zenodo (Javadi, 2026).

## Author contributions

**Alireza Javadi:** Conceptualization; Formal analysis; Investigation; Methodology; Software; Validation; Visualization; Writing – original draft. **Hamid Soltanian-Zadeh:** Supervision; Writing – review and editing. **Mehdi Sanayei:** Conceptualization; Methodology; Project administration; Supervision; Writing – original draft; Writing – review and editing. **Karim Rajaei:** Conceptualization; Methodology; Project administration; Supervision; Writing – original draft; Writing – review and editing.

## Notes

### Competing Interest Statement

The authors have declared no competing interest.

