## Supplementary Materials for "Dorsolateral pulvinar contributes to cortical scene-selective network coupling"

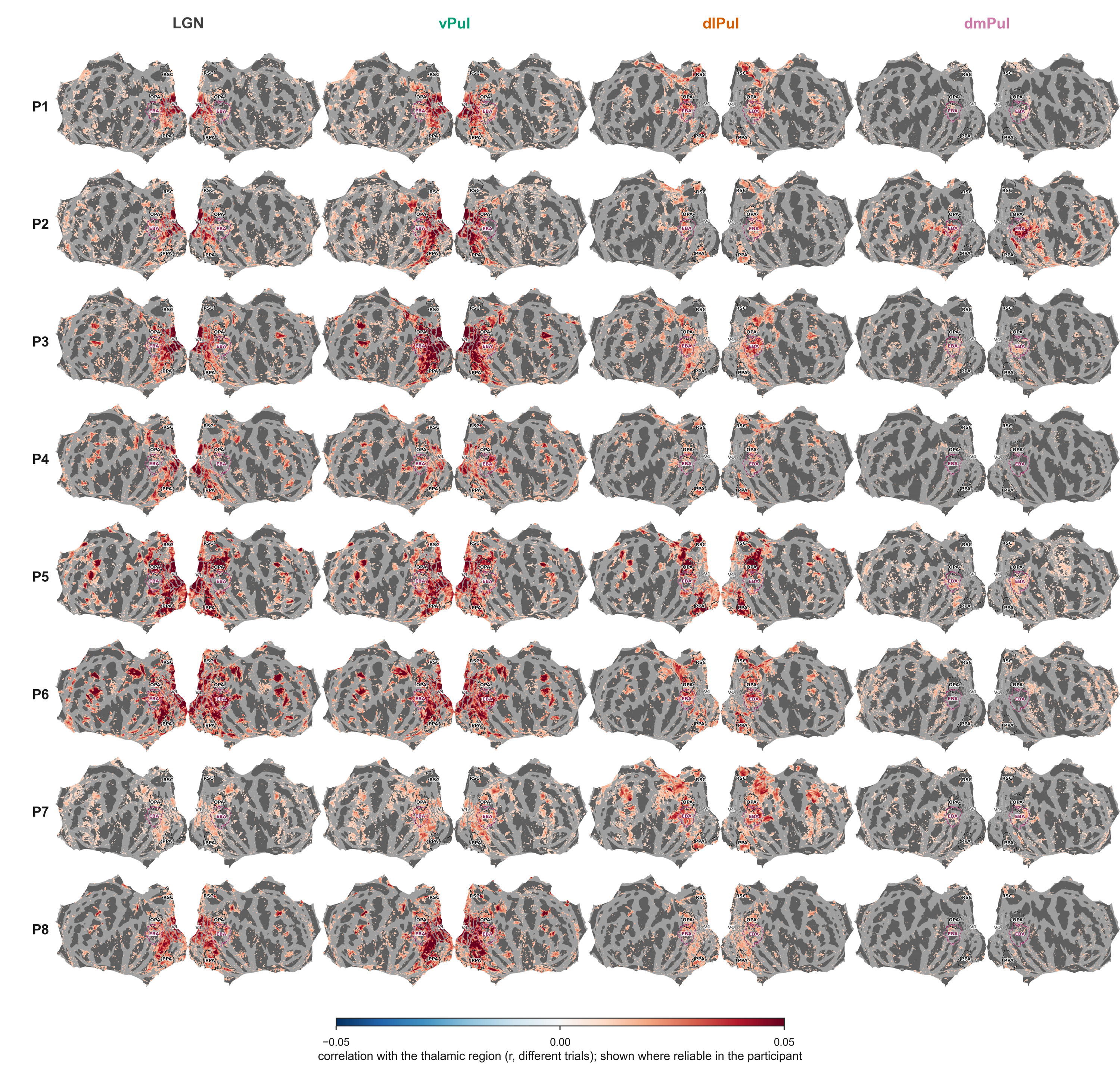

**Supplementary Figure 1. Coupling of each thalamic subregion with the cortex in each participant.** Different-trial correlation between the mean response of each thalamic subregion (LGN, vPul, dlPul and dmPul; columns) and each cortical vertex, for each of the eight participants (P1–P8; rows), on the flattened cortical surface (left and right hemispheres; one color scale for all panels, ±0.05). A vertex is shown where its correlation was reliable in that participant (more than 1.645 standard errors above zero, one-sided), the participant-level version of the rule of Figure 1A. Outlines: V1–V3 (gray), OPA, PPA and RSC (black) and EBA (purple), from NSD’s group probability maps (probability ≥ 0.5). Where no value is shown, the gray background shows cortical folding (light, gyri; dark, sulci).

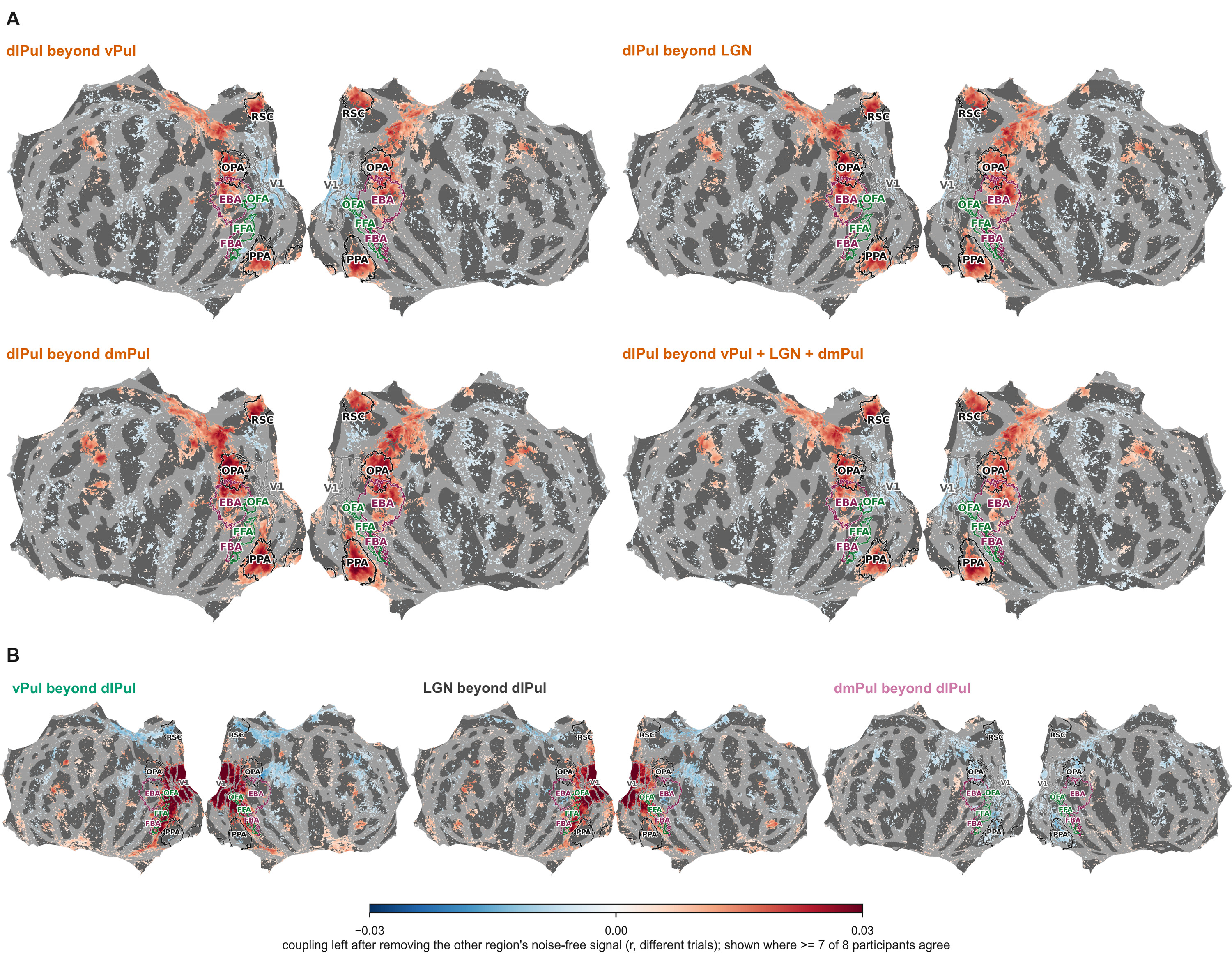

**Supplementary Figure 2. Coupling of dlPul with the cortex beyond the other thalamic subregions, and of the other subregions beyond dlPul.** Group mean (8 participants) of the different-trial correlation between a thalamic subregion and each cortical vertex after removing the part shared with another subregion, on the flattened cortical surface (left and right hemispheres; color scale ±0.03), shown where at least 7 of 8 participants agreed in sign. A. dlPul beyond vPul, beyond LGN, beyond dmPul and beyond all three together. B. vPul, LGN and dmPul beyond dlPul. The shared part was removed with the noise-corrected partial correlation of Figures 1 and 2: the other subregion’s correlation with the vertex, multiplied by the correlation between the two subregions and divided by the other subregion’s reliability (the correlation of its responses between presentations), was subtracted from the correlation of interest; when three subregions were removed together, their correlations with one another were taken into account. Because a single presentation of a thalamic subregion is mostly noise, the correlations between subregions and their reliabilities were taken from the average of the 8 participants and applied to each participant’s maps. Outlines: V1–V3 (gray), OPA, PPA and RSC (black), EBA and FBA (purple), and OFA and FFA (green), from NSD’s group probability maps (probability ≥ 0.5). Where no value is shown, the gray background shows cortical folding (light, gyri; dark, sulci).

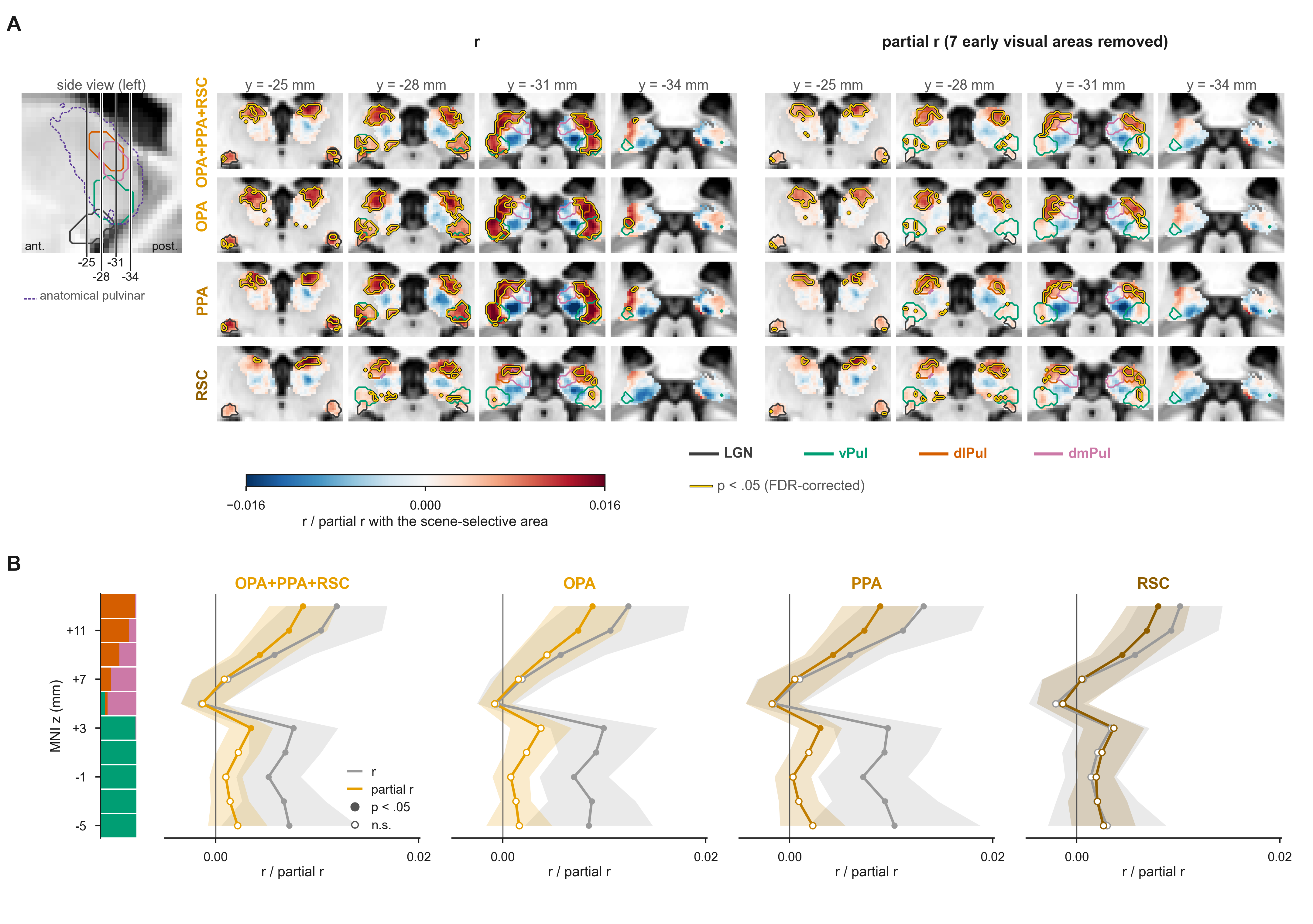

**Supplementary Figure 3. Coupling of each scene-selective area with the thalamus before and after removing early visual cortex.** A. Correlation of each thalamic voxel with the mean of the three scene-selective areas (top row, OPA+PPA+RSC, as in Figure 2A) and with OPA, PPA and RSC separately (lower rows), as r (left) and as noise-corrected partial r with the seven early visual areas removed (right); mean of 8 participants; coronal slices at y = −25, −28, −31 and −34 mm; one color scale for all maps (±0.016). Yellow contours indicate significant voxels (one-sided t(7) across participants, p < 0.05, FDR-corrected over voxels within each map). Left, side view of the left thalamus showing where the slices lie, as in Figure 2. B. Coupling with each area from inferior to superior, as r (gray) and as partial r (color), computed as in Figure 2B (vPul, dlPul and dmPul voxels grouped in 2-mm bins of MNI z; bins with ≥ 5 of 8 participants); the colored bar shows the share of vPul, dlPul and dmPul voxels in each bin. Lines show the mean of 8 participants and shaded bands the 95% CI. Filled markers: p < 0.05 (t-test against 0, FDR-corrected over the bins, separately for each area and for r and partial r); open markers, not significant.

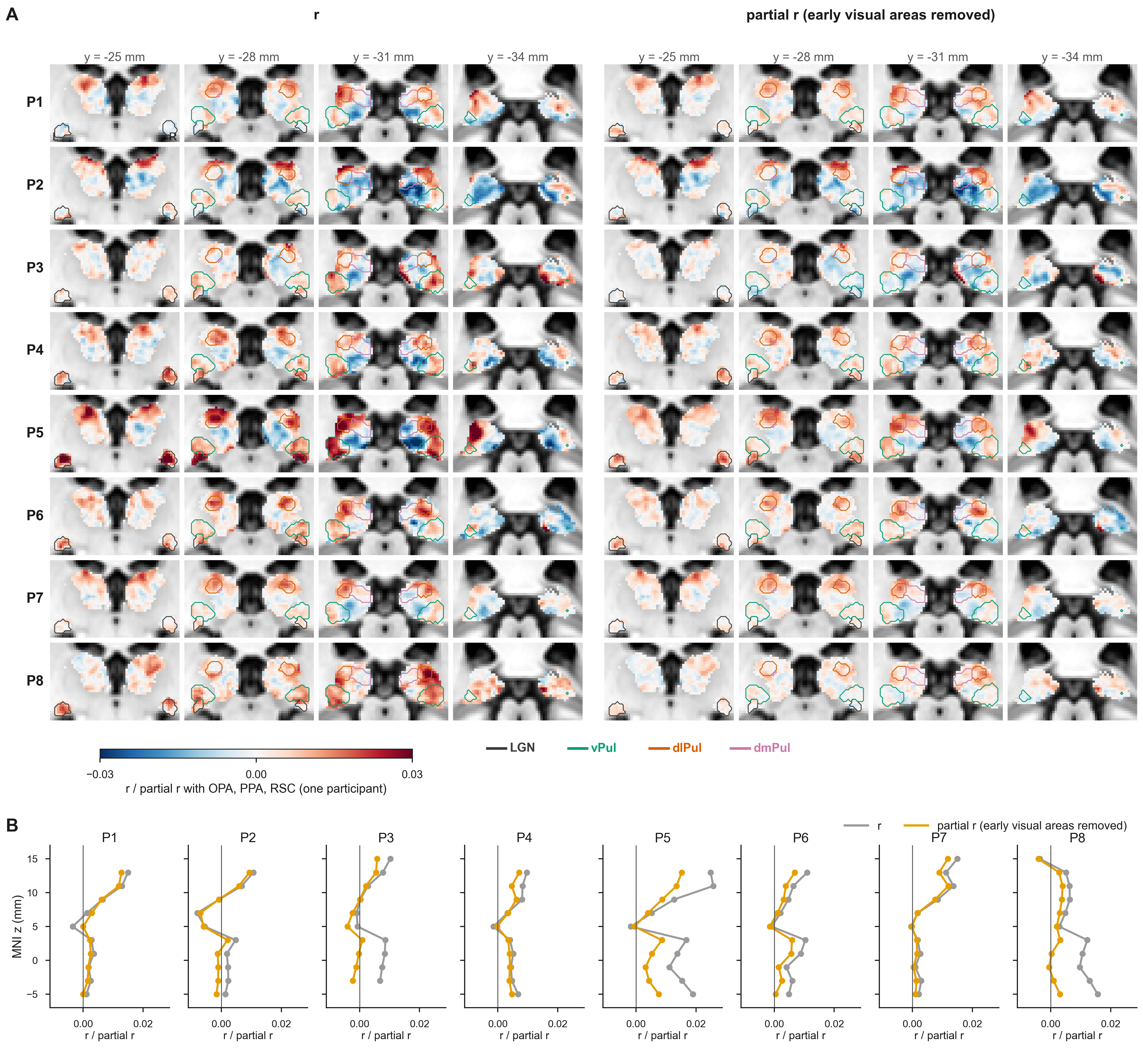

**Supplementary Figure 4. Coupling of the scene-selective areas with the thalamus in each participant.** A. Correlation of each thalamic voxel with the scene-selective areas (the maps of OPA, PPA and RSC averaged, as in Figure 2A), as r (left) and as noise-corrected partial r with the seven early visual areas removed (right), for each of the eight participants (P1–P8; rows). Values were computed in each participant’s own space and moved to MNI space; coronal slices at y = −25, −28, −31 and −34 mm on the participants’ mean T1 image; one color scale for all maps (±0.03). Outlines: LGN (dark gray), vPul (green), dlPul (orange) and dmPul (pink). B. Each participant’s coupling from inferior to superior, as r (gray) and as partial r (orange), computed as in Figure 2B (vPul, dlPul and dmPul voxels grouped in 2-mm bins of MNI z). No significance is shown, because the tests of Figure 2 are made across participants.

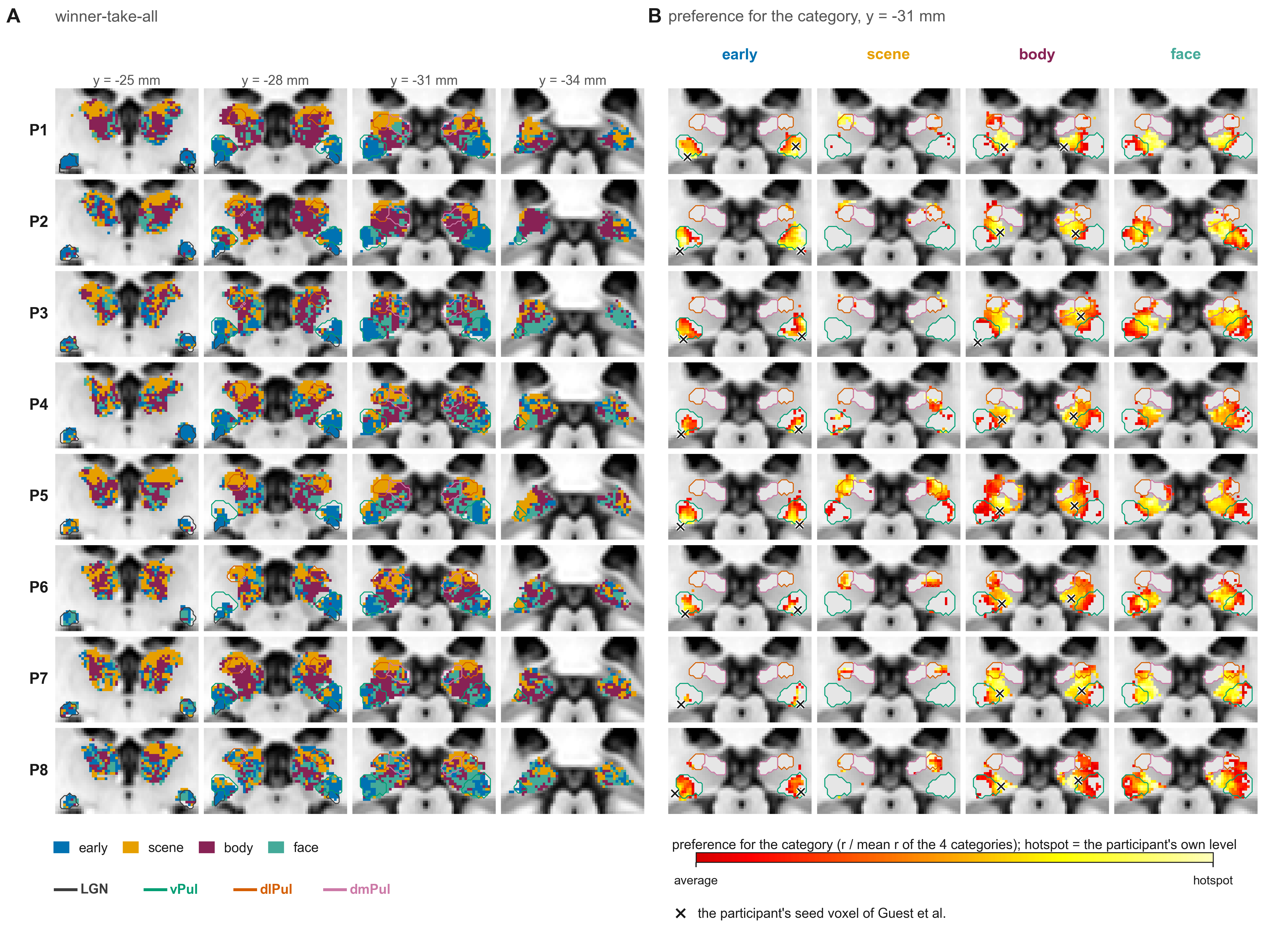

**Supplementary Figure 5. Cortical categories coupled with each part of the pulvinar in each participant.** A. Winner-take-all map of connective fields for each of the eight participants (P1–P8; rows), computed as in Figure 3A: for every voxel, the cortical area whose best patch gave the highest cross-validated correlation won, and the color shows the category whose winning share most exceeded chance (100 session-preserving shifts); voxels where no category exceeded chance by more than 0.02 are left blank. Coronal slices at y = −25, −28, −31 and −34 mm. B. Preference of each voxel for each category at y = −31 mm, computed as in Figure 3B (the category’s cross-validated correlation divided by the mean over the four categories, where this mean exceeded 0.01), from the average (dark red) to the participant’s own hotspot level (bright yellow). Crosses mark the participant’s own seed voxels of Guest et al. (the contrast peak in the early panel and the body peak in the body panel). Maps are shown in MNI space on the participants’ mean T1 image. Outlines: LGN (dark gray), vPul (green), dlPul (orange) and dmPul (pink).

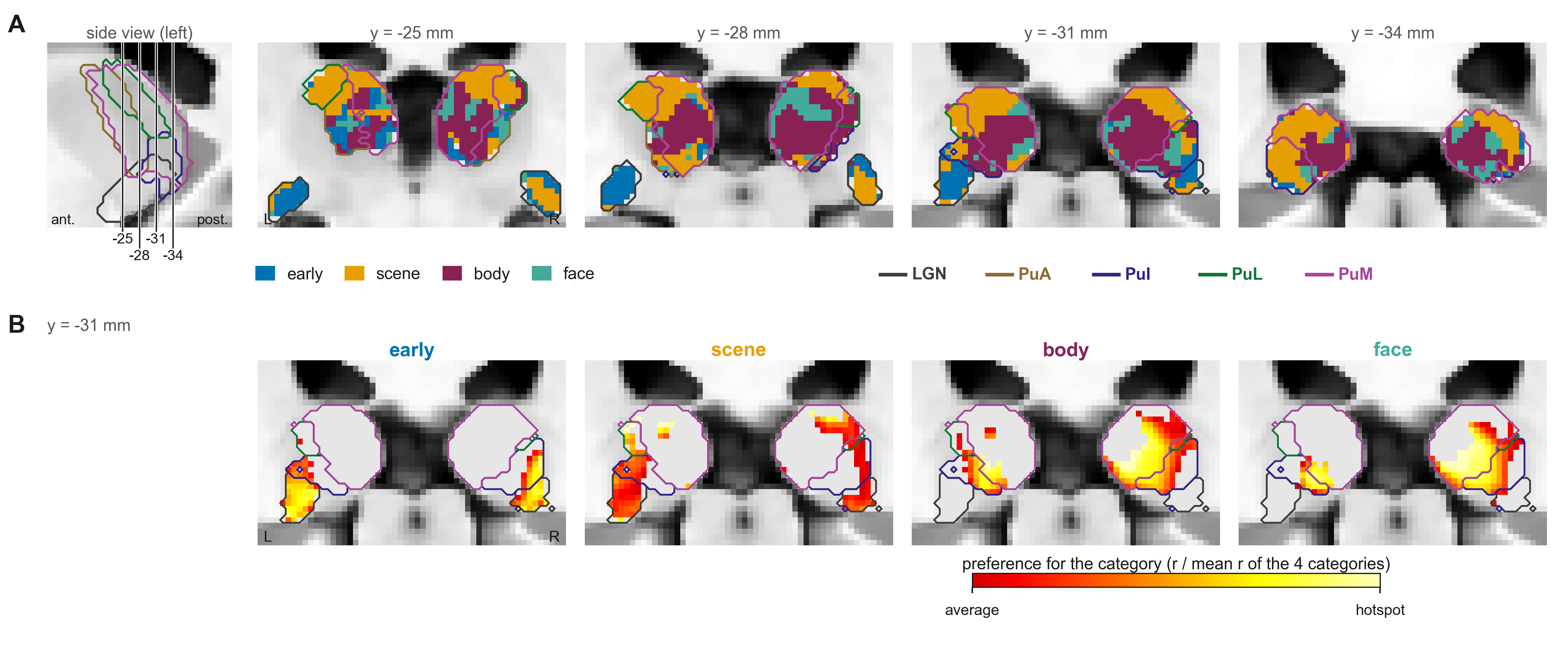

**Supplementary Figure 6. Connective fields in an independent dataset (LAION-fMRI), with LAION images.** The analysis and layout are those of Figure 3, for the five LAION-fMRI participants and the 4,882–4,884 LAION images that each participant saw at least four times. Because the dataset has no functionally defined subregions of the thalamus, the outlines show the thalamic nuclei segmented with FreeSurfer in each participant: LGN (dark gray), PuA (brown), PuI (dark blue), PuL (green) and PuM (purple); in MNI space, each voxel shows the nucleus to which it belonged in at least three of the five participants. A. Winner-take-all map of connective fields, with each cortical area as the source and each voxel of the pulvinar and LGN as the target. For every voxel, the area whose best patch gave the highest cross-validated correlation won. The color shows the category whose winning share most exceeded chance across participants; voxels where no category exceeded chance by more than 0.02 are left blank. Chance was the share won after 1,000 session-preserving shifts of the image order. Coronal slices at y = −25, −28, −31 and −34 mm; left, side view of the left thalamus (mean T1 at x = −16 mm; anterior on the left) showing where the slices lie, with the nuclei projected onto it. B. Preference of each voxel for each category at y = −31 mm: the category’s cross-validated correlation divided by the mean over the four categories, computed for the 35% of voxels with the highest mean (r > 0.0049), the share of voxels that the threshold of Figure 3 kept in NSD. The color runs from the average (dark red) to the category’s hotspot (the 20th-highest preference in each hemisphere, averaged over the two; bright yellow), and only voxels with above-average preference are shown. Group maps (n = 5; voxels with values from at least three participants) are shown in MNI space on the participants’ mean T1 image. L, left; R, right.

**Supplementary Table 1. Coupling of each thalamic region with each cortical area.** t(7), one-sample t-test of each participant’s observed value minus the mean of that participant’s own null distribution (10,000 session-preserving shifts in part a, 1,000 in part b); p (FDR), Benjamini–Hochberg-corrected over the 44 tests of part a and over the 20 tests of part b; n significant, number of participants with a one-sided p < 0.05 against their own null distribution.

**A. Coupling (r)**

| **thalamic region** | **cortical area** | **r** | **95% CI** | **t(7)** | **p (FDR)** | **n significant** |
| --- | --- | --- | --- | --- | --- | --- |
| LGN | early visual (V1–hV4) | 0.0291 | [0.0213, 0.0369] | 8.88 | 0.0011 | 8/8 |
| LGN | faces (OFA, FFA) | 0.0178 | [0.0073, 0.0282] | 4.01 | 0.012 | 7/8 |
| LGN | OFA | 0.0183 | [0.0078, 0.0288] | 4.10 | 0.011 | 7/8 |
| LGN | FFA | 0.0172 | [0.0059, 0.0285] | 3.59 | 0.020 | 7/8 |
| LGN | bodies (EBA, FBA) | 0.0091 | [0.0014, 0.0169] | 2.77 | 0.047 | 6/8 |
| LGN | EBA | 0.0055 | [-0.0014, 0.0124] | 1.89 | 0.15 | 5/8 |
| LGN | FBA | 0.0128 | [0.0039, 0.0217] | 3.38 | 0.024 | 8/8 |
| LGN | scene (OPA, PPA, RSC) | 0.0121 | [0.0023, 0.0220] | 2.94 | 0.038 | 6/8 |
| LGN | OPA | 0.0146 | [0.0033, 0.0260] | 3.08 | 0.033 | 6/8 |
| LGN | PPA | 0.0145 | [0.0036, 0.0255] | 3.16 | 0.030 | 7/8 |
| LGN | RSC | 0.0073 | [-0.0006, 0.0152] | 2.19 | 0.11 | 5/8 |
| vPul | early visual (V1–hV4) | 0.0340 | [0.0241, 0.0438] | 8.19 | 0.0011 | 8/8 |
| vPul | faces (OFA, FFA) | 0.0280 | [0.0197, 0.0362] | 7.92 | 0.0011 | 8/8 |
| vPul | OFA | 0.0301 | [0.0213, 0.0389] | 8.01 | 0.0011 | 8/8 |
| vPul | FFA | 0.0258 | [0.0162, 0.0355] | 6.30 | 0.0035 | 8/8 |
| vPul | bodies (EBA, FBA) | 0.0172 | [0.0100, 0.0244] | 5.55 | 0.0035 | 8/8 |
| vPul | EBA | 0.0142 | [0.0077, 0.0208] | 5.08 | 0.0046 | 7/8 |
| vPul | FBA | 0.0202 | [0.0117, 0.0286] | 5.58 | 0.0035 | 8/8 |
| vPul | scene (OPA, PPA, RSC) | 0.0126 | [0.0058, 0.0193] | 4.42 | 0.0080 | 8/8 |
| vPul | OPA | 0.0186 | [0.0108, 0.0264] | 5.68 | 0.0035 | 8/8 |
| vPul | PPA | 0.0156 | [0.0076, 0.0236] | 4.60 | 0.0068 | 7/8 |
| vPul | RSC | 0.0035 | [-0.0029, 0.0099] | 1.30 | 0.32 | 4/8 |
| dlPul | early visual (V1–hV4) | 0.0035 | [-0.0015, 0.0085] | 1.63 | 0.22 | 4/8 |
| dlPul | faces (OFA, FFA) | 0.0018 | [-0.0060, 0.0096] | 0.55 | 0.64 | 3/8 |
| dlPul | OFA | 0.0005 | [-0.0073, 0.0083] | 0.14 | 0.89 | 3/8 |
| dlPul | FFA | 0.0031 | [-0.0052, 0.0115] | 0.89 | 0.46 | 5/8 |
| dlPul | bodies (EBA, FBA) | 0.0114 | [0.0060, 0.0167] | 5.05 | 0.0046 | 7/8 |
| dlPul | EBA | 0.0143 | [0.0087, 0.0199] | 6.07 | 0.0035 | 8/8 |
| dlPul | FBA | 0.0084 | [0.0026, 0.0143] | 3.44 | 0.023 | 7/8 |
| dlPul | scene (OPA, PPA, RSC) | 0.0177 | [0.0102, 0.0252] | 5.62 | 0.0035 | 8/8 |
| dlPul | OPA | 0.0206 | [0.0107, 0.0306] | 4.97 | 0.0048 | 8/8 |
| dlPul | PPA | 0.0183 | [0.0104, 0.0262] | 5.55 | 0.0035 | 8/8 |
| dlPul | RSC | 0.0141 | [0.0077, 0.0205] | 5.18 | 0.0046 | 7/8 |
| dmPul | early visual (V1–hV4) | -0.0030 | [-0.0062, 0.0003] | -2.08 | 0.12 | 0/8 |
| dmPul | faces (OFA, FFA) | 0.0026 | [-0.0035, 0.0087] | 1.03 | 0.40 | 4/8 |
| dmPul | OFA | 0.0005 | [-0.0055, 0.0066] | 0.24 | 0.84 | 3/8 |
| dmPul | FFA | 0.0047 | [-0.0024, 0.0118] | 1.59 | 0.22 | 5/8 |
| dmPul | bodies (EBA, FBA) | 0.0040 | [-0.0038, 0.0117] | 1.22 | 0.33 | 4/8 |
| dmPul | EBA | 0.0039 | [-0.0037, 0.0114] | 1.22 | 0.33 | 5/8 |
| dmPul | FBA | 0.0040 | [-0.0040, 0.0121] | 1.20 | 0.33 | 4/8 |
| dmPul | scene (OPA, PPA, RSC) | -0.0021 | [-0.0080, 0.0038] | -0.78 | 0.51 | 0/8 |
| dmPul | OPA | -0.0028 | [-0.0077, 0.0020] | -1.27 | 0.33 | 0/8 |
| dmPul | PPA | -0.0026 | [-0.0092, 0.0040] | -0.87 | 0.47 | 0/8 |
| dmPul | RSC | -0.0008 | [-0.0078, 0.0063] | -0.26 | 0.84 | 4/8 |

**B. Unique coupling (noise-corrected partial r)**

| **thalamic region** | **cortical area** | **partial r** | **95% CI** | **t(7)** | **p (FDR)** | **n significant** |
| --- | --- | --- | --- | --- | --- | --- |
| LGN | early visual, scene areas removed | 0.0545 | [0.0406, 0.0683] | 9.31 | 0.00034 | 8/8 |
| LGN | scene, early visual removed | 0.0114 | [0.0018, 0.0209] | 2.89 | 0.058 | 6/8 |
| LGN | OPA, early visual removed | 0.0092 | [-0.0017, 0.0202] | 2.03 | 0.11 | 4/8 |
| LGN | PPA, early visual removed | 0.0110 | [0.0007, 0.0213] | 2.59 | 0.060 | 5/8 |
| LGN | RSC, early visual removed | 0.0138 | [0.0046, 0.0231] | 3.62 | 0.024 | 6/8 |
| vPul | early visual, scene areas removed | 0.0587 | [0.0443, 0.0730] | 9.64 | 0.00034 | 8/8 |
| vPul | scene, early visual removed | 0.0064 | [0.0009, 0.0119] | 2.80 | 0.059 | 4/8 |
| vPul | OPA, early visual removed | 0.0060 | [0.0004, 0.0116] | 2.60 | 0.060 | 4/8 |
| vPul | PPA, early visual removed | 0.0047 | [-0.0008, 0.0102] | 2.08 | 0.11 | 3/8 |
| vPul | RSC, early visual removed | 0.0085 | [0.0007, 0.0163] | 2.61 | 0.060 | 4/8 |
| dlPul | early visual, scene areas removed | -0.0037 | [-0.0102, 0.0029] | -1.30 | 0.29 | 0/8 |
| dlPul | scene, early visual removed | 0.0224 | [0.0144, 0.0305] | 6.68 | 0.0014 | 7/8 |
| dlPul | OPA, early visual removed | 0.0250 | [0.0167, 0.0333] | 7.23 | 0.0012 | 8/8 |
| dlPul | PPA, early visual removed | 0.0221 | [0.0134, 0.0309] | 6.13 | 0.0019 | 7/8 |
| dlPul | RSC, early visual removed | 0.0201 | [0.0114, 0.0287] | 5.47 | 0.0031 | 7/8 |
| dmPul | early visual, scene areas removed | -0.0051 | [-0.0102, 0.0001] | -2.25 | 0.091 | 0/8 |
| dmPul | scene, early visual removed | -0.0018 | [-0.0121, 0.0086] | -0.42 | 0.72 | 0/8 |
| dmPul | OPA, early visual removed | -0.0023 | [-0.0109, 0.0063] | -0.62 | 0.65 | 1/8 |
| dmPul | PPA, early visual removed | -0.0025 | [-0.0141, 0.0091] | -0.52 | 0.69 | 0/8 |
| dmPul | RSC, early visual removed | -0.0006 | [-0.0120, 0.0109] | -0.13 | 0.90 | 2/8 |
